# Engineered lymphatic-specific VEGF-C protects retinal neurons

**DOI:** 10.64898/2026.12.10.773109

**Authors:** Ju Hyun Lee, Zixuan Peng, Ting Zhou, Jianqi Chen, Xiangyun Yin, John Huck, Sophia Zhang, Suzanne Fischer, Ryeongeun Cho, Jack Wheeler, Samantha E Kraus, Huiping Dong, Hyojeong Ha, Ashley Kristant Albizu, Mathilde Poulet, Jennifer Beecham, Sophie Luyten, Yingting Zhu, Zhidong Li, Xiaorui Wei, George Mourgkos, Luiz Henrique Geraldo, Ewa Folta-Stogniew, Soshian Sarafpour, Anne Eichmann, Jean-Leon Thomas, Tamas Horvath, W. Mark Saltzman, Esak Lee, Kevin Boye, Ho Min Kim, Yehong Zhuo, Akiko Iwasaki, Eric Song, Aaron Ring

## Abstract

As the leading cause of irreversible blindness worldwide, glaucoma is characterized by progressive retinal neurodegeneration, for which elevated intraocular pressure (IOP) is the major modifiable risk factor^1^. Despite advances in understanding its genetic basis, translation into therapeutic targets remains limited. Here, using Mendelian randomization to screen druggable proteins, we identify VEGFR-3 as a protective target in glaucoma. This receptor drives the growth of lymphatic and lymphatic-like vessels involved in aqueous humour outflow^2–4^ and in a recently identified posterior drainage pathway^5^. However, its principal ligand VEGF-C also activates VEGFR-2, which can induce harmful angiogenesis^6–8^. We therefore used directed evolution to generate lymphatic-specific VEGF-C (LS-VEGF-C) that retains high affinity for VEGFR-3 and shows no detectable VEGFR-2 binding, with selection converging predominantly on one receptor-binding residue. We further show that, unlike wild-type VEGF-C, LS-VEGF-C drives VEGFR-3-dependent signalling and lymphatic growth without ocular vascular toxicity. It substantially and durably reduces IOP in normotensive animals across species and in two complementary mouse models of ocular hypertension, even when given as eye drops. In addition, it confers neuroprotection in both glaucoma and excitotoxic injury models and accelerates subretinal fluid clearance, with intravitreal delivery being more effective. These results reveal that selective VEGFR-3 agonism can lower IOP and protect retinal neurons, highlighting the potential of targeting ocular lymphatic drainage with LS-VEGF-C for glaucoma and other neurodegenerative diseases.

## Results

Glaucoma is the leading cause of irreversible vision loss worldwide^1^. Current medical and surgical therapies all act by lowering intraocular pressure, and predominantly act on fluid dynamics in the anterior segment of eye. Topical medications require daily dosing and sustained adherence. Yet, vision loss can nevertheless continue despite pressure control and can occur at pressures within the normal range^9^. These observations have motivated efforts to identify additional therapeutic targets, but translation into clinically effective therapies remains limited. Human genetics provides a powerful framework for prioritising therapeutic candidates^10^. Whereas genome-wide association studies (GWAS) identify disease-associated genetic variants, Mendelian Randomization (MR) uses genetic information to estimate the likely effect of a candidate target on disease risk.

### VEGFR-3 nomination as a protective druggable target for glaucoma

To identify therapeutic targets whose modulation might reduce glaucoma risk, we performed a MR screen integrating deCODE plasma protein quantitative trait loci (pQTLs)^11^, genetic variants that set the circulating abundance of a given protein, together with multi-trait glaucoma GWAS summary statistics^12^. We focused on 241 proteins that had available pQTLs and were included in the Tier1 druggable gene set^13^, comprising targets of approved or clinical-stage drugs, so that any finding would be directly actionable. (Fig. 1a). After false discovery rate correction, *FLT4*, also known as vascular endothelial growth factor receptor 3 (VEGFR-3), was the only target for which higher genetically predicted protein abundance was associated with lower primary open angle glaucoma risk (Fig. 1b).

**Figure 1:**
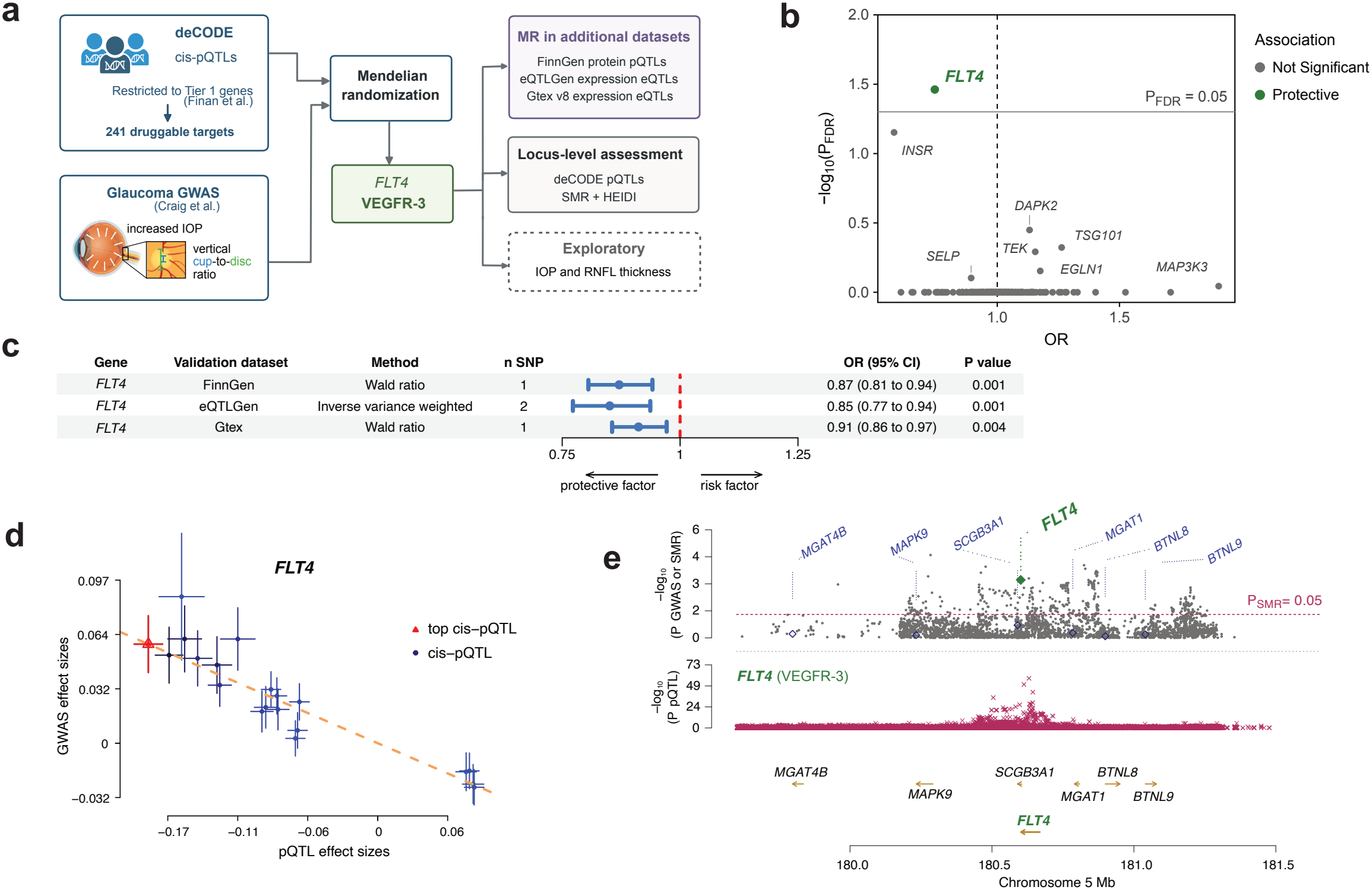
Mendelian randomization identifies *FLT4* (VEGFR-3) as a protective target for glaucoma. a, Schematic workflow of analyses. **b,** Mendelian randomization (MR) associations between Tier 1 druggable targets and glaucoma risk using multi-trait glaucoma GWAS summary statistics (effective sample size equivalent to 20,582 glaucoma cases and 119,318 controls) and deCODE protein quantitative trait loci (pQTLs; sample size = 35,559). OR, odds ratio. **c,** Forest plots showing MR validation of *FLT4* with glaucoma risk using three additional datasets: FinnGen pQTLs (sample size = 619), eQTLGen eQTLs (sample size = 31864) and GTEx v8 eQTLs (sample size = 670). Data are ORs with 95% confidence intervals, estimated using the Wald ratio (single SNP) or inverse-variance weighting (multiple SNPs). **d,** Summary-data-based MR (SMR) scatter plot of glaucoma GWAS effect sizes versus deCODE pQTL effect sizes for cis-pQTL SNPs at the *FLT4* locus. Error bars represent the standard errors of SNP effects; orange dashed line indicates SMR effect estimate. **e,** Regional association plot at the *FLT4* locus. Top, glaucoma GWAS association signals (grey dots) and SMR association results (diamonds); middle, *FLT4* pQTL association signals from deCODE proteomic data; bottom, gene positions and transcriptional orientations.

We further validated the protective association of VEGFR-3 using additional datasets. MR estimates from FinnGen pQTLs, eQTLGen and GTEx v8 eQTLs consistently indicated lower glaucoma risk and were nominally significant (Fig. 1c and Extended Data Fig. 1a). Summary-data-based MR (SMR) of the deCODE data supported an inverse association between genetically predicted VEGFR-3 abundance and glaucoma risk (Fig. 1d). Regional association plots showed overlapping signals for glaucoma risk and VEGFR-3 protein abundance at the *FLT4* locus, suggesting a shared genetic basis for the two traits (Fig. 1e).

We next examined whether *FLT4* (VEGFR-3) was also implicated in intraocular pressure (IOP) and retinal nerve fibre layer (RNFL) thickness, two key clinical measures used to assess and monitor glaucoma^16^. Using GWAS summary statistics^17,18^, we found consistently inverse associations with IOP, with significance in the FinnGen MR and deCODE SMR analyses (Extended Data Fig. 1b, c, e). For RNFL thickness, eQTLGen and GTEx v8 eQTLs MR analysis linked higher *FLT4* expression to greater thickness (Extended Data Fig. 1b, d). These exploratory findings suggest that VEGFR-3 expression and signalling may be associated with IOP and RNFL thickness. Together, these findings identify VEGFR-3 as a high-priority druggable target for glaucoma and provide a rationale for testing VEGFR-3 agonism as a therapeutic strategy.

### Engineering a high-affinity VEGFR-3-specific agonist

VEGF-C is the principal endogenous ligand of VEGFR-3, and its best-characterized function is to drive lymphatic vessel growth. However, VEGF-C also activates VEGFR-2, which can induce angiogenesis and vascular leakage^6–8^ (Fig. 2a). The eye is particularly vulnerable to neovascularization, which threatens vision in proliferative diabetic retinopathy and neovascular age-related macular degeneration, and compromises corneal graft survival^19–21^. Previous studies have developed the VEGFR-3-selective variant VEGF-C156S (and its mouse counterpart C152S) to avoid unwanted angiogenesis, but subsequent studies reported lower VEGFR-3 affinity and weaker lymphangiogenic activity than wild-type VEGF-C (WT-VEGF-C) ^22–25^.

**Figure 2:**
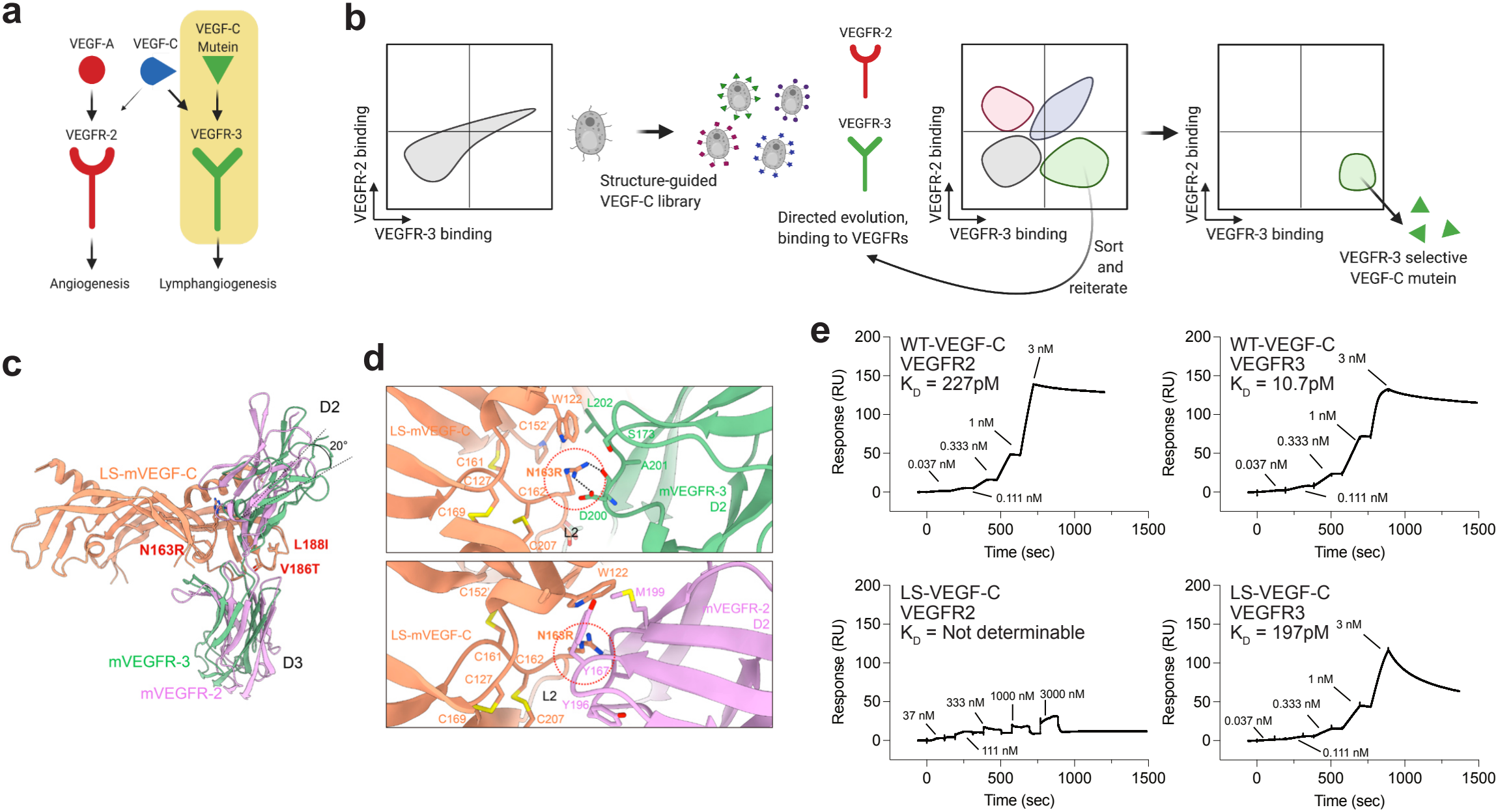
Directed evolution and structural modelling of lymphatic-specific VEGF-C (LS-VEGF-C), a high-affinity VEGFR-3-specific ligand. a, Graphical illustration of VEGF-A, VEGF-C (WT-VEGF-C), and VEGF-C mutein (LS-VEGF-C), their relative affinities for VEGFR-2 and VEGFR-3 (indicated by size of arrow), and downstream effect of angiogenesis or lymphangiogenesis. **b,** Schematic of VEGF-C mutein development through use of structure-guided VEGF-C library, with selection for VEGFR-3 binding and counter-selection for VEGFR-2 binding. **c,** Superposition of AlphaFold 3-predicted LS-mVEGF-C–mVEGFR-3 D2–D3 (green) and LS-mVEGF-C–mVEGFR-2 D2–D3 (magenta) complexes, aligned on LS-mVEGF-C (salmon; Cα RMSD = 0.31 Å). The angular difference between the receptor D2 domains is indicated. N163R, V186T and L188I are shown as sticks and labelled in red. **d,** Close-up views of the predicted interfaces in (**c**) around Arg163, with VEGFR-3 D2 above and VEGFR-2 D2 below. Selected residues are shown as labelled sticks. Dashed lines indicate predicted polar or electrostatic interactions; red dotted circles highlight Arg163. **e,** Surface plasmon resonance (SPR) analysis of WT-VEGF-C and LS-VEGF-C binding to VEGFR-2 (left column) and VEGFR-3 (right column).

We therefore carried out a directed-evolution campaign on WT-VEGF-C, selecting for VEGFR-3 binding and counter-selecting against VEGFR-2 (Fig. 2b). Guided by the VEGFR-2 and VEGFR-3 crystal structures^26,27^, we identified fourteen potential receptor-contact positions to generate a yeast-display library (Extended Data Fig. 2b, c). While WT-VEGF-C bound both receptors as expected, six rounds of increasingly stringent selection ultimately yielded a population of yeast that retained VEGFR-3 binding but showed no detectable VEGFR-2 binding (Extended Data Figs. 2a, c, d and 3a). Sequencing of this enriched population revealed a predominance of substitutions (98.9%) at position 163, with less frequent changes at positions 186 and 188 (∼20% each) (Extended Data Fig. 2e).

To understand the structural basis of this receptor selectivity, we first compared recently solved cryo-EM structures of human WT-VEGF-C–receptor complexes^26,28^. VEGFR-2 can bind closer to WT-VEGF-C than VEGFR-3 does around Asn167 (the residue equivalent to mouse Asn163) (Extended Data Fig. 2f, g). Yet, the relatively small Asn side chain fits within either interface, consistent with the ability of WT-VEGF-C to bind both receptors. We then used AlphaFold 3^29^ to predict how the substitutions in mouse LS-VEGF-C could alter these interactions. Among the 3 substitutions, N163R lies near the centre of the receptor-binding interface, whereas V186T and L188I are located towards its periphery (Fig. 2c). Replacing Asn with the longer, positively charged Arg side chain changes both the spatial and electrostatic requirements at this site. Arg163 was predicted to fit within the more open VEGFR-3 interface and form favorable polar interactions, but encounter steric clashes with VEGFR-2 (Fig. 2d). The substituted positions and corresponding receptor-contact residues were conserved between mice and humans (Extended Data Fig. 2h). We then introduced these mutations into VEGF-C variants, which we refer to as lymphatic-specific VEGF-C (LS-VEGF-C).

We next compared the receptor-binding affinity and selectivity of LS-VEGF-C with those of WT-VEGF-C and the previously established VEGFR-3-selective mutein C152S. Surface plasmon resonance (SPR) measurements showed that LS-VEGF-C bound VEGFR-3 with picomolar affinity, similar to WT-VEGF-C (Fig. 2e). Substantial VEGFR-3 binding responses were evident at low picomolar concentrations of LS-VEGF-C, whereas C152S bound little even at micromolar concentrations (Fig. 2e; Extended Data Fig. 3c). Yeast-display assays likewise showed markedly reduced VEGFR-3 binding by C152S relative to WT-VEGF-C, while the population enriched after six rounds of selection showed binding comparable to the WT-VEGF-C (Extended Data Fig. 3a, b). Most importantly, while retaining its high VEGFR-3 affinity, LS-VEGF-C also exhibits strong receptor selectivity, with VEGFR-2 binding not determinable even at micromolar concentrations (Fig. 2e). Together, these data suggest that directed evolution yielded a VEGFR-3-specific VEGF-C variant (LS-VEGF-C), which retains picomolar affinity.

### LS-VEGF-C selectively activates VEGFR-3 signalling without inducing ocular vascular toxicity

We next asked whether the receptor selectivity and affinity of LS-VEGF-C translated into selective cellular signalling and effective lymphatic function. VEGFR-2 and VEGFR-3 activate overlapping downstream pathways, including phosphorylation of ERK and AKT^22, 30^. We therefore measured how VEGFR-3 knockdown affected ERK phosphorylation in response to WT- or LS-VEGF-C in human dermal lymphatic endothelial cells (HDLECs), which express both receptors. WT-, but not LS-VEGF-C, induced detectable VEGFR-2 phosphorylation (Fig. 3a). Both ligands nevertheless activated ERK, indicating that LS-VEGF-C retains agonist activity without measurable VEGFR-2 engagement. Silencing VEGFR-3 reduced the response to LS-VEGF-C to unstimulated levels without abolishing that to WT-VEGF-C, supporting VEGFR-3-dependent signalling by LS-VEGF-C (Fig. 3a, b).

**Figure 3:**
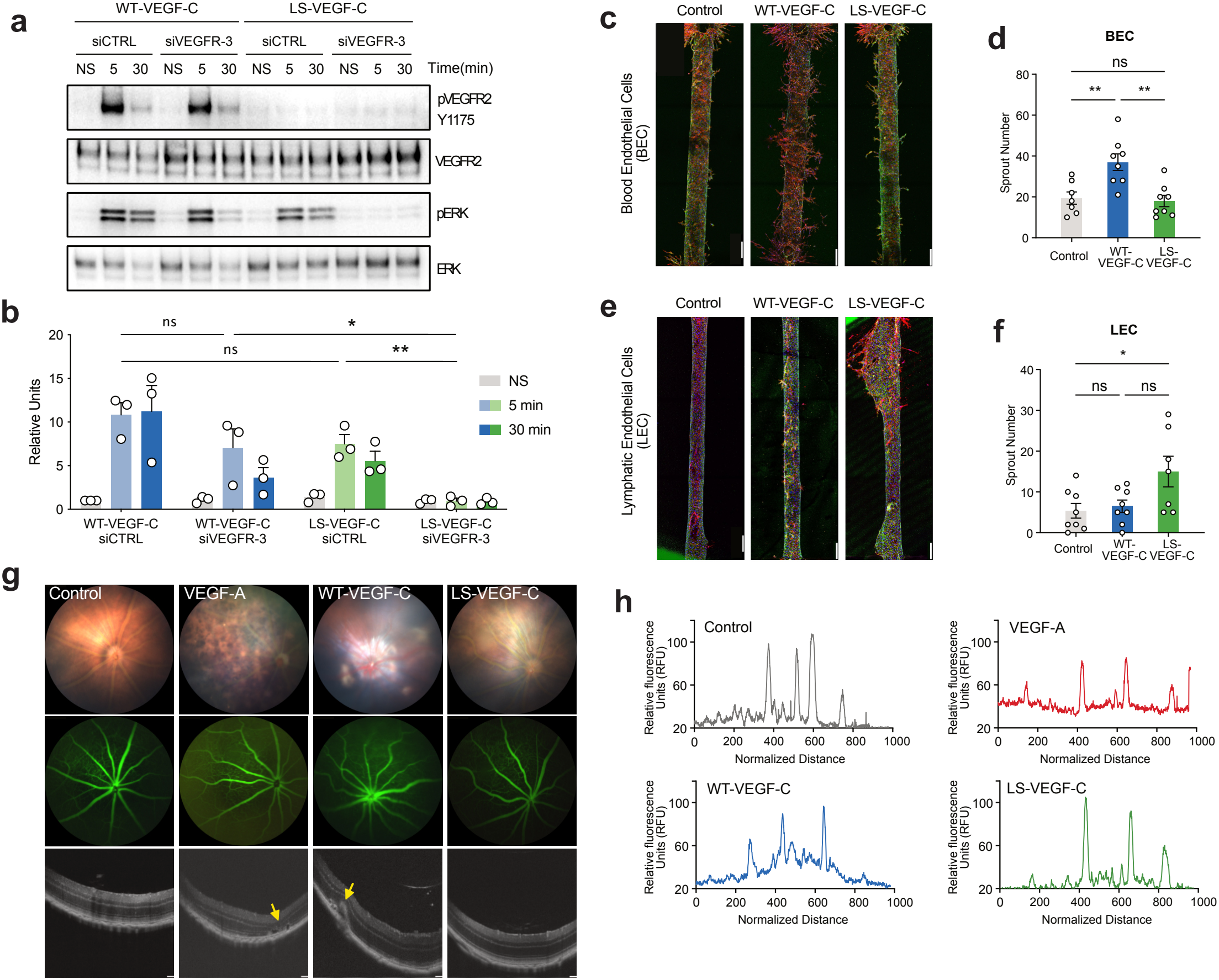
LS-VEGF-C selectively activates VEGFR-3 signaling without inducing ocular vascular toxicity. a, Western blot of phosphorylated VEGFR-2 (Y1175), VEGFR-2, phosphorylated ERK (pERK) and total ERK in human dermal lymphatic endothelial cells (HDLECs) with or without knockdown of VEGFR-3. Cells were left unstimulated (NS) or treated with WT-VEGF-C or LS-VEGF-C for 5 or 30 min (*n*=3). **b,** Densitometric quantification of pERK in **a**. **c–f,** Representative images of engineered blood endothelial vessels (**c**) and lymphatic endothelial vessels (**e**) treated with WT-VEGF-C or LS-VEGF-C, and quantification of sprout numbers (**d** and **f**, respectively). (VE-cadherin, green; Actin, red; DAPI, blue). *n* = 7–8 per group. **g,** Representative fundus (top), fluorescein angiography (middle) and OCT (bottom) images 30 days after intravitreal injection of AAV vectors encoding VEGF-A, WT-VEGF-C or LS-VEGF-C (*n* = 5). **h,** Normalized measurements of fluorescence intensity across the fluorescein angiographs in (**g).** Sharp peaks above a low baseline indicate fluorescence confined to blood vessels, whereas sustained elevated fluorescence between peaks indicates leakage into the extravascular space. Data are presented as mean ± s.e.m. *P* values were calculated by two-way ANOVA with Dunnett’s multiple-comparisons test (**b**) or one-way ANOVA with Tukey’s HSD test (**d, f**). \**P* < 0.05; \*\**P* < 0.01; ns, not significant.

To assess the functional consequences of this signalling selectivity, we evaluated the effects of both ligands on sprouting of engineered blood and lymphatic vessels in microfluidic cultures. LS-VEGF-C promoted lymphatic sprouting and did not increase that of blood vessels (Fig. 3c–f). Although WT-VEGF-C binds both VEGFR-2 and -3 (Fig. 2), it increased blood vessel sprout number and length without significantly enhancing either measure in lymphatic vessels (Fig. 3c–f; Extended Data Fig. 3e), similar to previous microfluidic studies of human lymphatic vessels, sprouting in the presence of WT-VEGF-C ranged from sparse to extensive^31,32^.

In addition, LS-VEGF-C promoted the proliferation of HDLECs (R-2^+^ R-3^+^) but not HUVECs (R-2^+^) (Extended Data Fig. 3f). We also assessed vessel barrier and drainage functions by tracking fluorescent dextran passage out of blood vessels and from an adjacent acellular channel into lymphatic vessels, respectively. Compared with control, LS-VEGF-C did not significantly alter blood vessel permeability and showed a trend of modestly increased lymphatic dextran drainage (Extended Data Fig. 3g, h). These findings show that the receptor selectivity of LS-VEGF-C translates into selective increasing lymphatic function and growth.

To further evaluate its potential adverse impact on the ocular vasculature, we delivered AAV vectors encoding VEGF-A, WT- or LS-VEGF-C by intravitreal injection and examined the eyes 1 month later. In the anterior segment, VEGF-A induced florid corneal and iris neovascularization, and although WT-VEGF-C caused no obvious vessel growth, it caused pronounced corneal edema and leakage, evident by the corneal cloudiness, while eyes treated with LS-VEGF-C remained clear (Extended Data Fig. 4a). Clinical grading confirmed corneal toxicity with VEGF-A and WT-VEGF-C, whereas LS-VEGF-C did not differ from control (Extended Data Fig. 4b). In the posterior eye, VEGF-A and WT-VEGF-C caused fundus abnormalities, fluorescein leakage on angiography and subretinal fluid accumulation on OCT (Fig. 3g, h). These abnormalities were not apparent following LS-VEGF-C treatment. As a parallel assessment of vascular leakage, we quantified retinal accumulation of systemically administered Evans blue, confirming increased leakage with VEGF-A and WT-VEGF-C but not LS-VEGF-C (Extended Data Fig. 4c). To confirm the activity, we measured AKT phosphorylation following intravitreal administration of either ligand. Phospho-flow cytometry of ocular endothelial cells showed that the AKT response to LS-VEGF-C was restricted to VEGFR-3-positive cells, whereas WT-VEGF-C also induced pAKT in VEGFR-3-negative cells (Extended Data Fig. 3d). In summary, these results demonstrate that LS-VEGF-C promotes lymphatic activity and growth by selectively activating VEGFR-3 signalling. Additionally, it avoids VEGFR-2-associated angiogenesis and vascular leakage, addressing a key limitation for ophthalmic translation.

### LS-VEGF-C lowers IOP and is neuroprotective

Intraocular pressure (IOP) is largely set by aqueous humour outflow, which drains through lymphatic or lymphatic-like structures, notably Schlemm’s canal, trabecular meshwork, conjunctival and proposed ciliary body lymphatics^2–4,33–35^. Previous studies have reported that WT-VEGF-C can lower IOP in animal models, alone or as an adjunct to glaucoma surgery, although the beneficial effects were modest^2,36^. More recently, lymphatic drainage has also been described in the posterior segment^5^ (Extended Data Fig. 5a). Having established the lymphatic selective LS-VEGF-C, we reasoned that it might lower IOP more stably given its lack of angiogenic activity.

We first characterized the effects of WT- and LS-VEGF-C on WT mice via different administration routes (Fig. 4a, b). Intracameral and intravitreal (IVT) injection of WT-VEGF-C, but not topical application, lowered IOP, in line with earlier reports of intracameral VEGF-C^2^; the effect peaked within the first two days and waned thereafter (Fig. 4a). By contrast, LS-VEGF-C reduced IOP by all three routes, and rather than resolving within days, each reduction persisted for at least a week, with eye drops and IVT injection still holding IOP below baseline at day 10 (Fig. 4b). Given the similar IOP reductions observed with topical and intracameral LS-VEGF-C, both of which mainly act on the anterior segment, we then carried forward the topical and intravitreal routes in subsequent experiments.

**Figure 4:**
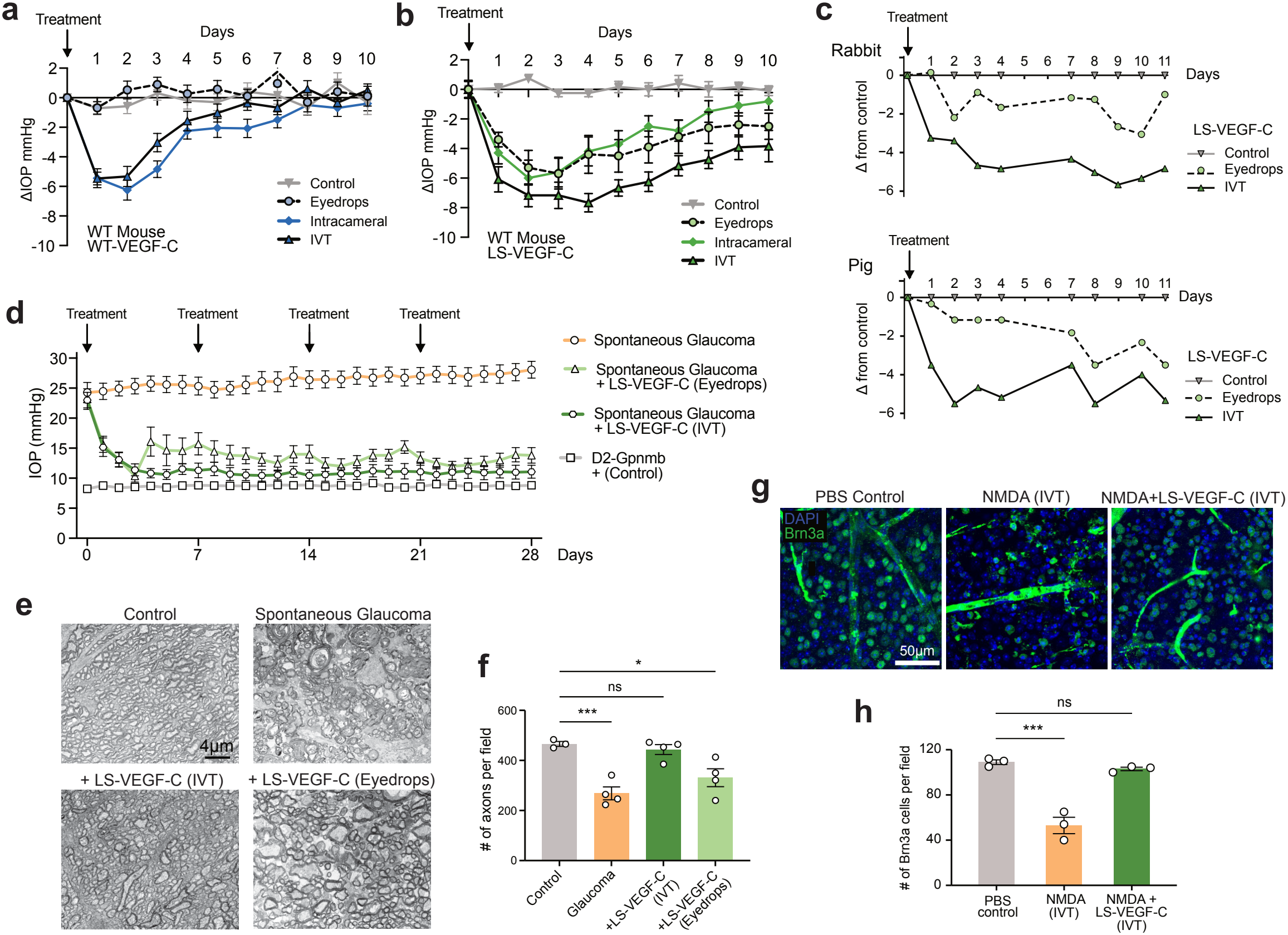
LS-VEGF-C persistently lowers intraocular pressure and exerts pressure-independent neuroprotective effects. a, b, Intraocular pressure measurements of WT mice after topical (Eyedrops), intracameral or intravitreal administration of WT-VEGF-C (**a**; control, *n* = 16; Eyedrops, *n* = 19; Intracameral, *n* = 20; IVT, *n* = 28) or LS-VEGF-C (**b**; control, *n* = 12; Eyedrops, *n* = 10; Intracameral, *n* = 10; IVT, *n* = 12). **c,** Rabbits (top) and pigs (bottom) were treated with topical (Eyedrops) or intravitreal LS-VEGF-C and monitored daily for intraocular pressure (control, *n* = 6; Eyedrops, *n* = 6; IVT, *n* = 6). Studies were completed with the help of comparative biosciences, an independent contract research organization. **d,** IOP measurements over 28 days in D2-Gpnmb^+^ control mice (*n* = 17) and DBA2J spontaneous glaucoma mice left untreated (*n* = 15) or treated with LS-VEGF-C by IVT injection (*n* = 13) or Eyedrops (*n* = 11). **e, f,** Transmission electron micrographs and quantification of RGC axons in optic nerve cross-sections from D2-Gpnmb^+^ control mice (*n* = 3) and DBA2J glaucoma mice left untreated (*n* = 4) or treated with LS-VEGF-C by IVT injection (*n* = 4) or Eyedrops (*n* = 4). **g,** Fluorescence microscopy images of retinas from WT mice following intravitreal NMDA injection (RGC excitotoxicity model; Brn3a, green; DAPI, blue). **h,** Quantification of Brn3a⁺ RGCs per field in **g** (*n* = 3). Data are representative of at least two independent experiments, except for **c**. Data are shown as mean (**c**) and mean ± s.e.m in other plots. *P* values were calculated using a one-way ANOVA with multiple comparisons testing (Dunnett).

To determine whether this IOP-lowering effect extended to larger mammals, we tested LS-VEGF-C in rabbits and pigs. Both routes lowered IOP, with IVT injection giving a greater and more sustained reduction (Fig. 4c), suggesting its cross-species potential for therapeutic translation. As conventional glaucoma eye drops mainly act on aqueous humour production or outflow in the anterior segment, and the newly identified lymphatic drainage pathways in the posterior eye offer a potentially complementary mechanism (Extended Data Fig. 5a), we tested whether combining these drugs with intravitreal LS-VEGF-C could further lower IOP in normotensive mice. All five FDA-approved eye drops lowered IOP transiently (Extended Data Fig. 5b, c). Pretreatment with intravitreal LS-VEGF-C enhanced the peak IOP-lowering effect of these drugs, although the combination offered no apparent additional benefit over LS-VEGF-C alone (Extended Data Fig. 5d), likely due to a floor effect of LS-VEGF-C on IOP.

To further evaluate whether LS-VEGF-C could relieve pathologically elevated IOP, we next turned to two complementary mouse models of glaucoma. In the induced model, anterior chamber injection of microbeads blocked aqueous outflow^37^, resembling the obstruction in acute angle-closure glaucoma (Extended Data Fig. 6c). Intravitreally administered LS-VEGF-C was able to revert the elevated IOP close to baseline on average, whereas topical administration led to a more modest reduction (Extended Data Fig. 6d, e). Imaging of Brn3a^+^ retinal ganglion cells (RGCs) supported a neuroprotective effect of LS-VEGF-C (Extended Data Fig. 6f). Intravitreal treatment significantly increased the survival of RGCs in acute glaucoma, although the benefit of topical administration was less pronounced (Extended Data Fig. 6g). In the spontaneous DBA2J pigment dispersion model^38^, chronic ocular hypertension develops in a proportion of animals after 6–8 months (Extended Data Fig. 6a). After screening weekly for elevated IOP, affected mice received weekly topical or intravitreal LS-VEGF-C, with D2-Gpnmb⁺ mice serving as normotensive controls. Both methods of administration led to IOP decreases in the range of the control mice (Fig. 4d; Extended Data Fig. 6b). Evaluation of optic nerve axons showed that intravitreal intervention largely helped preserve both axonal integrity and number (Fig. 4e, f). Interestingly, topical treatment offered diminished protection despite a similar reduction in IOP, suggesting that IOP lowering may not fully explain the observed neuroprotection (Fig. 4d–f).

In addition to pressure-related damage, the accumulation of neurotoxic metabolites and excessive excitatory signalling have been implicated in RGC death in glaucoma^39^. Given the role of VEGF-C in lymphatic drainage, which has been shown to clear such substances and other waste from the brain^40,41^, we therefore asked whether LS-VEGF-C could protect retinal neurons by enhancing the clearance of neurotoxic molecules, beyond its ability to lower IOP. Fluid accumulation is common in conditions such as age-related macular degeneration (AMD) and diabetic retinopathy and can lead to retinal cell death and vision loss. As a simplified setting, we mimicked excess fluid retention by injecting PBS into the subretinal space. While the fluid disappeared on its own over time, both intravitreal and topical LS-VEGF-C significantly accelerated fluid clearance, with the IVT route showing superior efficacy (Extended Data Fig. 6h, i). Finally, we tested LS-VEGF-C in a model of ocular neurotoxicity induced by intravitreal injection of the excitotoxic glutamatergic agonist N-methyl-D-aspartate (NMDA)^42^. Co-administration of LS-VEGF-C substantially preserved Brn3a⁺ RGCs, confirming a neuroprotective effect beyond IOP lowering (Fig. 4g, h). These results support LS-VEGF-C as a therapeutic candidate for sustained IOP control in glaucoma. Its effects on ocular fluid clearance and neuroprotection further provide a rationale for targeting ocular lymphatics in other retinal disorders involving fluid accumulation and neurodegeneration.

## Discussion

We began from human genetics, a Mendelian randomization screen across druggable plasma proteins returned one hit, *FLT4*, in the protective direction, and the same target was recently nominated by an independent multi-omics analysis^43^. Lymphatic and lymphatic-like structures have been proposed as targets in glaucoma before^2,3^, but VEGF-C has been difficult to pursue in the eye because of the angiogenic activity it carries through VEGFR-2^6–8^.

That constraint of lymphatic biology is not specific to the eye, and it explains why a field with a decade of striking mouse phenotypes has no targeted therapies. Work on meningeal and perineural lymphatics has relied on AAV-delivered or recombinant wild-type VEGF-C, on surgical or genetic ablation, and on photodynamic disruption^5,40,44–46^. These are tools for asking whether drainage matters. They are not therapies, because the ligand that drives lymphatic growth also drives angiogenesis and vascular leak, and the tissue where one most wants drainage is the one least able to tolerate either. Three decades of effort to separate the two activities had reached a mutein, C156S (human) C152S (mice), that gives up VEGFR-2 binding at the cost of most of its VEGFR-3 affinity^22, 23,25^, a deficit we reproduce directly (Fig. 2e; Extended Data Fig. 3a–c). Our selection took a different route, gaining selectivity by excluding VEGFR-2 from the binding interface rather than weakening the ligand, which is why picomolar affinity survived.

A single topical application of LS-VEGF-C lowered IOP for at least ten days in our models. This duration says something about mechanism and not only about dosing. Receptor occupancy decays within hours, so an effect lasting ten days reports a change in the drainage apparatus rather than continued signalling, and VEGFR-3 agonism in the adult eye therefore produces a structural change that persists without further ligand. We have not measured how long the induced vasculature is maintained or how quickly it regresses once dosing stops, which is the experiment that would tell us whether the remodelling is stable or requires tonic input. Recent work to identify distinct contributions of receptor signaling^30^ and parse downstream lymphatic sprouting and proliferation^47^ has highlighted the complementary contributions of VEGFR-2 and VEGFR-3 to lymphatic vessel growth. In particular, VEGFR-3 activation with C156S showed proliferation, VEGFR2 is additionally required for VEGF-C-mediated sprouting *in vivo*. By avoiding a VEGFR-2 “sink” through VEGFR-3-specific engagement while maintaining binding affinity similar to wild-type, LS-VEGF-C may preserve VEGFR-2 availability and work in combination with endogenous VEGFR-2 ligands to support sustained lymphatic remodeling. Furthermore, as we observe activation of AKT and ERK signaling without detectable phosphorylation of VEGFR-2 and demonstrate lymphatic sprouting *in vitro*, our results here also raise questions of whether receptor presence or receptor activation is required in lymphatic endothelial cell functions. LS-VEGF-C will be able to start asking many new questions in lymphatic biology which was not possible before.

One of these observations was already made in our manuscript where topical and intravitreal treatment lowered IOP comparably in DBA/2J mice, yet only intravitreal treatment preserved optic nerve axons, and in the NMDA model, which has no pressure component, LS-VEGF-C preserved RGCs. Pressure accounts for part of the protection and not all of it. The explanation our subretinal clearance data fit most directly is that the posterior drainage pathway^5^ removes neurotoxic solutes from the retina and optic nerve head, as meningeal lymphatics are proposed to do in the brain^40, 44^. The retina and optic nerve head would then have a clearance requirement that tonometry does not report, and the same argument applies wherever drainage failure has been tied to protein accumulation or neuroinflammation in the CNS.

Glaucoma has been defined around the one variable a clinic can measure. The genetic, pharmacological and anatomical evidence here points to a second one, which is how well the eye clears what accumulates in it. A ligand that acts on VEGFR-3 and nothing else is a way to move that variable and see what follows, in the eye first and in the rest of the central nervous system afterwards.

## Acknowledgements

The authors thank N. Brown, M.Crair, L. Del Priore, M. Linehan, D. Kieslich, and D. Ralston for technical assistance and helpful advice. The study was supported by Yale Dean’s funding (E.S.), Yale Innovation Fund (E.S.), ARPA-H GLIDE Program (E.S.), Burroghs Wellcome Fund CAMS (E.S.), the Sontag Foundation Distinguished Scientist Award (E.S.), and NIH Award NIH R01 HL165135 (E.L.). A.I. is an investigator of the Howard Hughes Medical Institute. The T200 Biacore instrumentation was supported by NIH Award S10RR026992-0110 (E.F.-S.).

## Author Contributions

J.H.L., Z.P., T.Z. and J.C. are co-first authors of this work. J.H.L., Z.P., T.Z. and J.C. carried out and designed experiments in this manuscript. J.H.L. and Z.P. wrote the manuscript. X.Y., J.H., S.Z., S.F., R.C., J.W., S.E.K., H.D., H.H., A.K.A., M.P., J.B., S.L., Y.Z., Z.L., X.W., G.M., L.H.G., E.F.S. performed experiments that contributed to this project. S.S., A.E., J.L.T., T.H., W.M.S., A.I., E.L., K.B., H.M.K., Y.Z. contributed to materials and resources allowing for this project to be completed. E.S. and A.R. conceptualized, obtained funding and supervised the work. All authors contributed to the editing of the text and figures of this manuscript.

---

**Extended Data Fig. 1:**
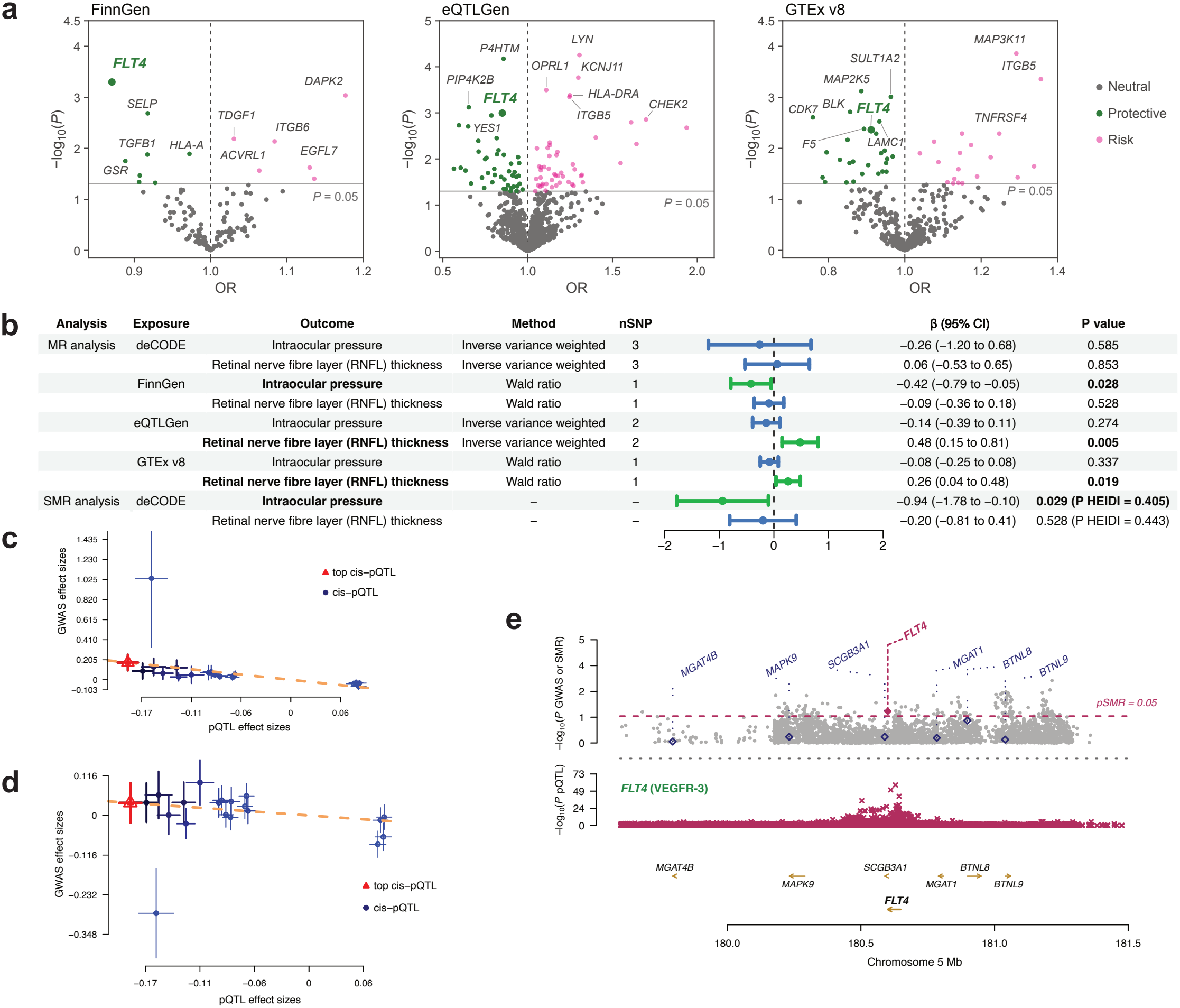
Additional genetic analyses of glaucoma risk and glaucoma-related ocular traits. a, Volcano plots of Mendelian randomization (MR) associations between Tier 1 druggable targets and glaucoma risk, using FinnGen pQTLs, eQTLGen eQTLs and GTEx v8 eQTLs. Targets with available MR estimates are shown, and the ten targets with the smallest *P* values in each dataset are labelled. All P values are nominal and presented for descriptive purposes only. **b,** Forest plots showing MR and SMR associations of *FLT4* with intraocular pressure (IOP) and retinal nerve fiber layer (RNFL) thickness, using GWAS summary statistics. MR analyses used deCODE and FinnGen pQTLs, eQTLGen eQTLs, and GTEx v8 eQTLs; SMR analyses used deCODE *FLT4* pQTLs. Data are effect estimates (β) with 95% confidence intervals. **c, d,** SMR scatter plots of IOP (**c**) and RNFL thickness (**d**) GWAS effect sizes versus deCODE pQTL effect sizes for cis-pQTL SNPs at the *FLT4* locus. Error bars indicate standard errors; orange dashed lines indicate SMR estimates. **e,** Regional association plot at the *FLT4* locus for IOP. Top, IOP GWAS association signals (grey dots) and SMR association results (diamonds); middle, *FLT4* pQTL association signals from deCODE proteomic data; bottom, gene positions and transcriptional orientations.

**Extended Data Fig. 2:**
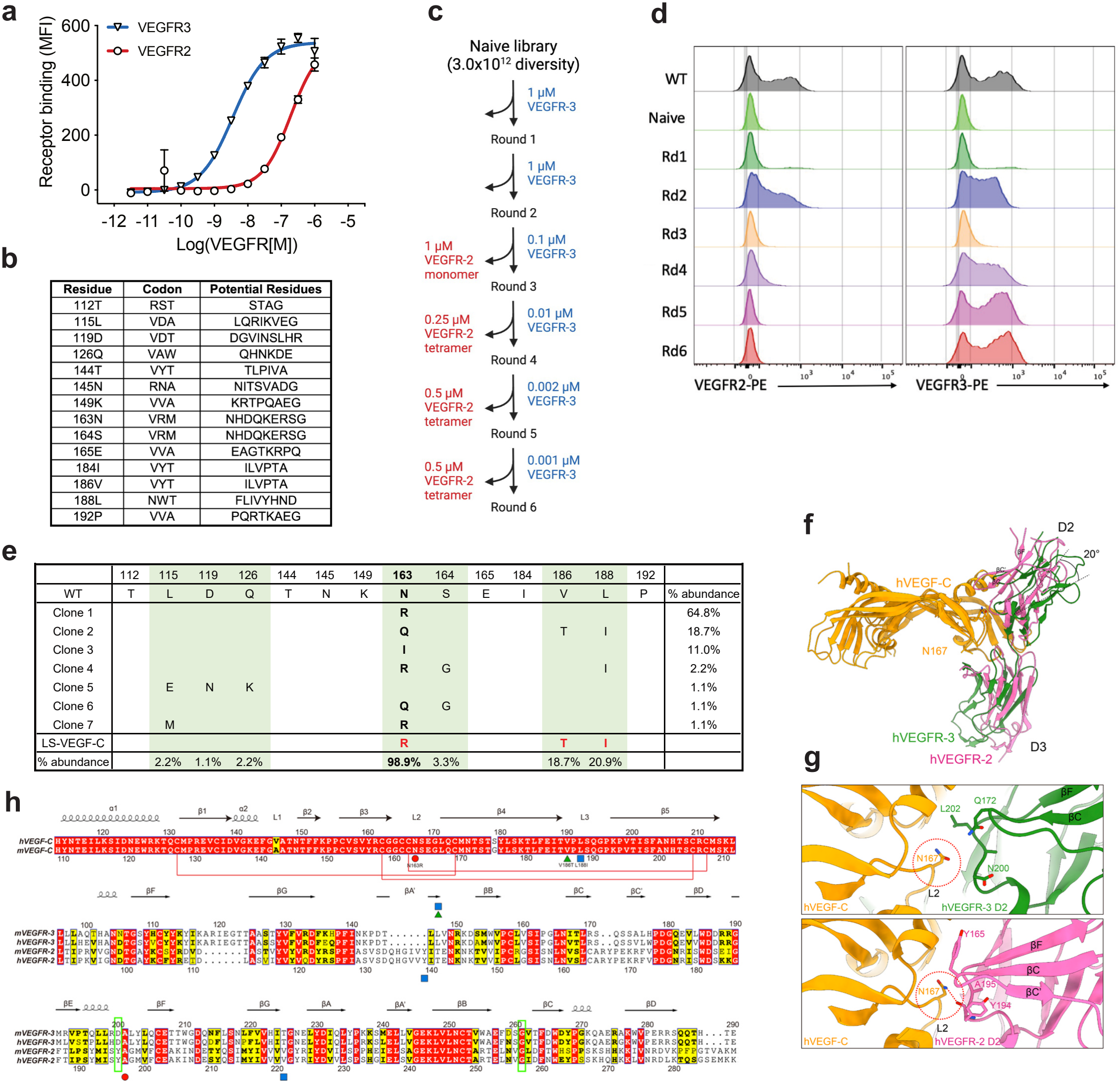
Library design, progressive enrichment of VEGFR-3-selective VEGF-C variants and comparison of receptor-binding interfaces. a, VEGFR-2 and VEGFR-3 binding assays of WT-VEGF-C displayed on the yeast cell surface. **b,** 14 key residues identified through analysis of the crystal structure of the VEGFR-3–WT-VEGF-C complex, with the corresponding degenerate codons and possible amino acids at each site. **c,** Directed-evolution selection through 6 rounds of positive selection for VEGFR-3 binding and counter-selection against VEGFR-2 binding. Receptor concentrations and the forms of VEGFR-2 used for counter-selection are indicated. **d,** Histogram overlays assessing VEGFR-2 and VEGFR-3 binding at each round of selection. **e,** Summary of selected clone sequences, their relative abundance and the final substitutions in LS-VEGF-C. Residue positions and WT amino acid identities are listed in the first two rows. Green columns indicate receptor-contact positions. The substitutions in LS-VEGF-C are highlighted in red. The relative abundance of individual clones and the frequency of substitutions at each residue position are indicated. **f,** Superposition of the experimentally determined hVEGF-C–hVEGFR-3 D2–D3 (green; PDB 21EI) and hVEGF-C–hVEGFR-2 D2–D3 (magenta; PDB 2X1W) complexes, aligned on the hVEGF-C dimer (orange; Cα RMSD = 1.036 Å). The angular difference between the receptor D2 domains is indicated. **g,** Close-up views of the hVEGF-C interface with hVEGFR-3 D2 (top) and hVEGFR-2 D2 (bottom) around N167. Selected interface residues are shown as sticks and labelled. Dashed lines indicate hydrogen-bond or electrostatic interactions, and red dotted circles highlight the N167 region. **h,** Sequence alignments of human and mouse VEGF-C (top) and VEGFR-3 and VEGFR-2 (bottom). Secondary-structure elements, VEGF-C loops L1–L3 and disulfide bonds (red lines) are indicated. Matching colored symbols mark LS-mVEGF-C mutation sites and corresponding receptor-contact residues. Green boxes indicate receptor residues involved in predicted mutation-dependent interactions.

**Extended Data Fig. 3:**
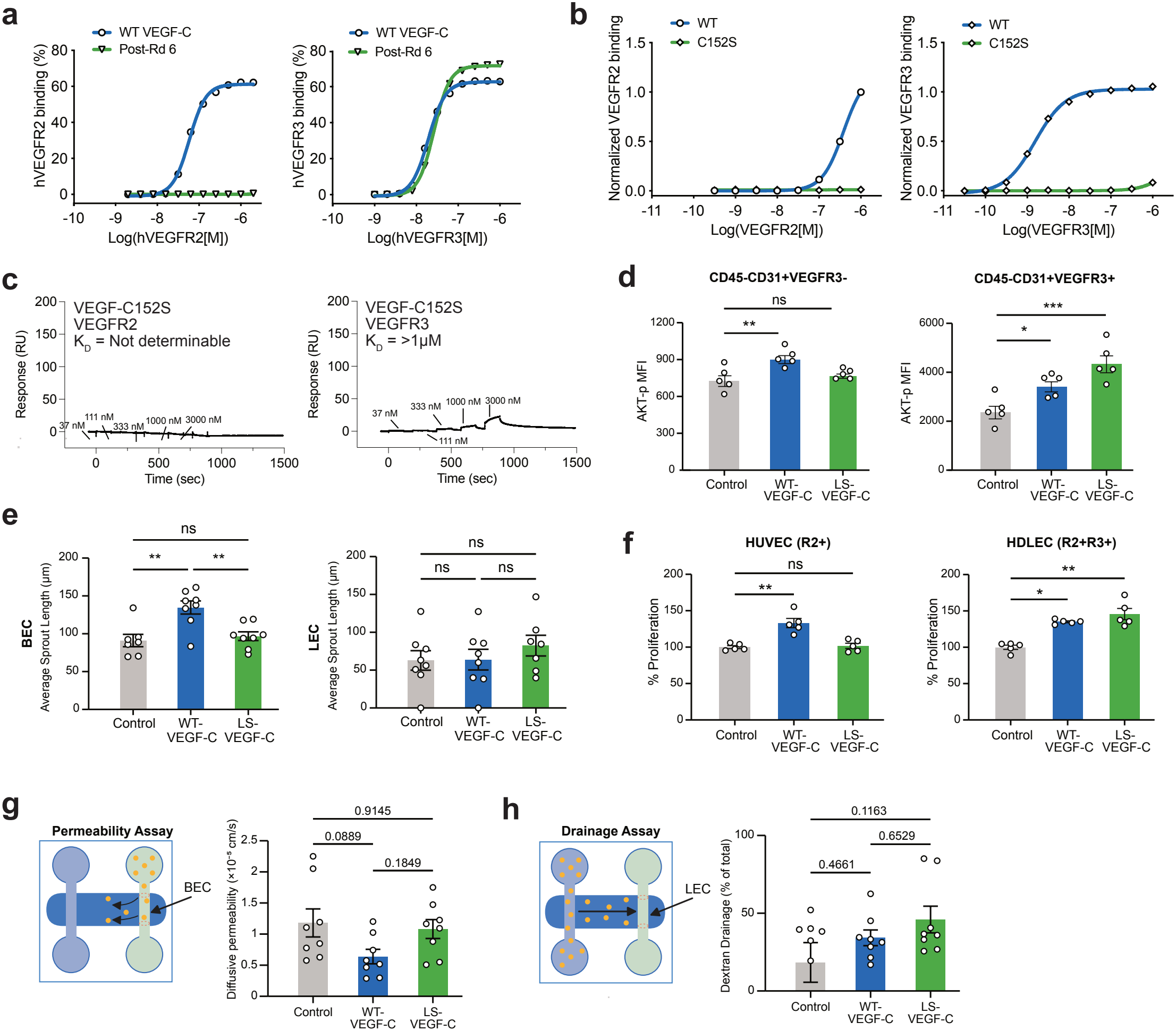
Receptor-binding analyses and effects of LS-VEGF-C on blood and lymphatic endothelial cells. a, VEGFR-2 and VEGFR-3 binding of WT-VEGF-C and the selected mutein population after 6 rounds of selection. **b,** Normalized VEGFR-2 and VEGFR-3 binding of WT-VEGF-C and VEGF-C152S. **c,** Surface plasmon resonance analysis of VEGF-C152S binding to VEGFR-2 and VEGFR-3. Ligand concentrations and dissociation constants (K_D_) are indicated. RU, response units. **d,** AKT phosphorylation in CD45⁻CD31⁺ endothelial cells with or without VEGFR-3 expression, after intravitreal administration of WT-VEGF-C or LS-VEGF-C (*n* = 5 mice). **e,** Quantification of average sprout length from engineered blood endothelial vessels (BEC) and lymphatic endothelial vessels (LEC) treated with WT-VEGF-C or LS-VEGF-C, *n* = 7–8 per group. **f,** Proliferation of human umbilical vein endothelial cells (HUVECs; VEGFR-2⁺) and human dermal lymphatic endothelial cells (HDLECs; VEGFR-2⁺VEGFR-3⁺) under control conditions or following treatment with WT-VEGF-C or LS-VEGF-C. **g,** Schematic of the permeability assay, in which fluorescent particles are added to the reservoirs of the engineered blood endothelial vessel to create hydrostatic pressure within the vessel lumen (left), and quantification of diffusive permeability in microfluidic chips (right). **h,** Schematic showing fluorescent particles introduced into the acellular channel to induce an interstitial fluid flow gradient towards the lymphatic vessel (left). Drainage is quantified as the percentage of total fluorescent particles drained (right). Data are mean ± s.e.m. *P*-values were calculated using a one-way ANOVA with Dunnett’s multiple-comparisons test or Tukey’s HSD test; \**P* < 0.05; \*\**P* < 0.01; ns, not significant.

**Extended Data Fig. 4:**
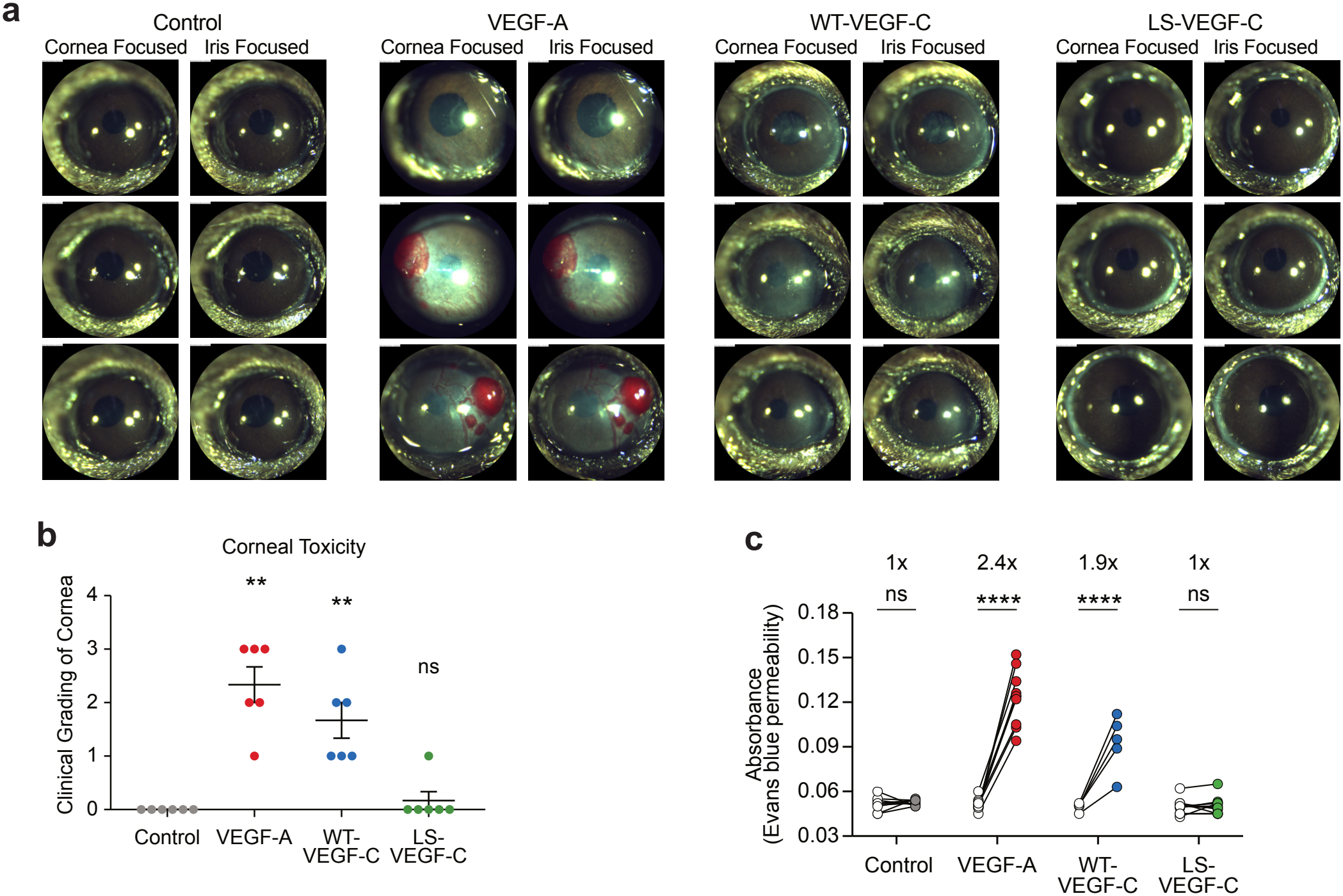
Unlike WT-VEGF-C, LS-VEGF-C shows no apparent adverse effects in vivo, as assessed by corneal angiogenesis and retinal vascular leakage. a, Representative images of the ocular surface (with the cornea or iris in focus) from WT mice 30 days after intravitreal injection of AAV vectors encoding VEGF-A, WT-VEGF-C or LS-VEGF-C (*n* = 6 mice; 3 eyes shown). **b,** Scoring of corneal toxicity observed (*n* = 6 mice), comparisons were made against control AAV. **c,** Quantification of systemically delivered Evans blue in the retina of mice receiving intravitreal injection of AAV control or VEGFs as indicated (*n* = 6–9). Data are representative of at least two independent experiments and are shown as mean ± s.e.m. *P*-values were calculated using two-sided exact rank-permutation tests with Holm correction or two-way ANOVA with multiple comparisons testing (Dunnett).

**Extended Data Fig. 5:**
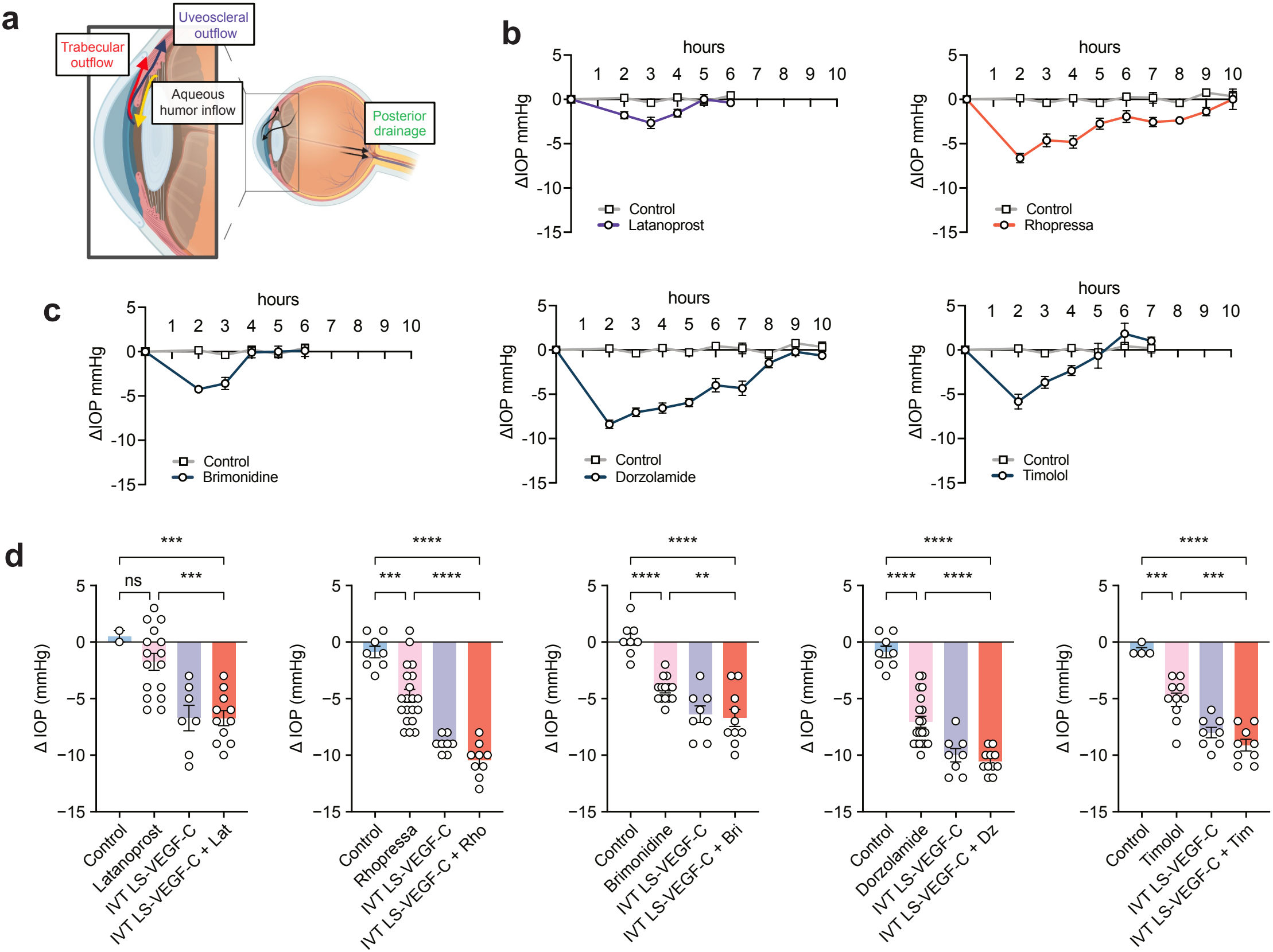
Intraocular pressure-lowering effects of conventional glaucoma drugs alone or in combination with LS-VEGF-C. a, Graphical representation with arrows indicating fluid flow into and out of the eye. **b, c,** IOP measurements after topical administration of current FDA-approved glaucoma drugs that increase aqueous humor outflow (latanoprost and Rhopressa; **b**) or reduce aqueous humor production (brimonidine, dorzolamide and timolol; **c**). Brimonidine also increases uveoscleral outflow. **d,** IOP reduction following treatment with topical glaucoma drugs, IVT LS-VEGF-C or their combination. Topical eye drops were administered alone or 2 days after IVT injection of LS-VEGF-C, and IOP was measured 3 h later for latanoprost or 2 h later for the other drugs. The LS-VEGF-C-only group was assessed 2 days after injection. Experiments were performed independently at least twice with similar results. Data are shown as mean ± s.e.m. *P* values were calculated using one-way ANOVA with Dunnett’s test.

**Extended Data Fig. 6:**
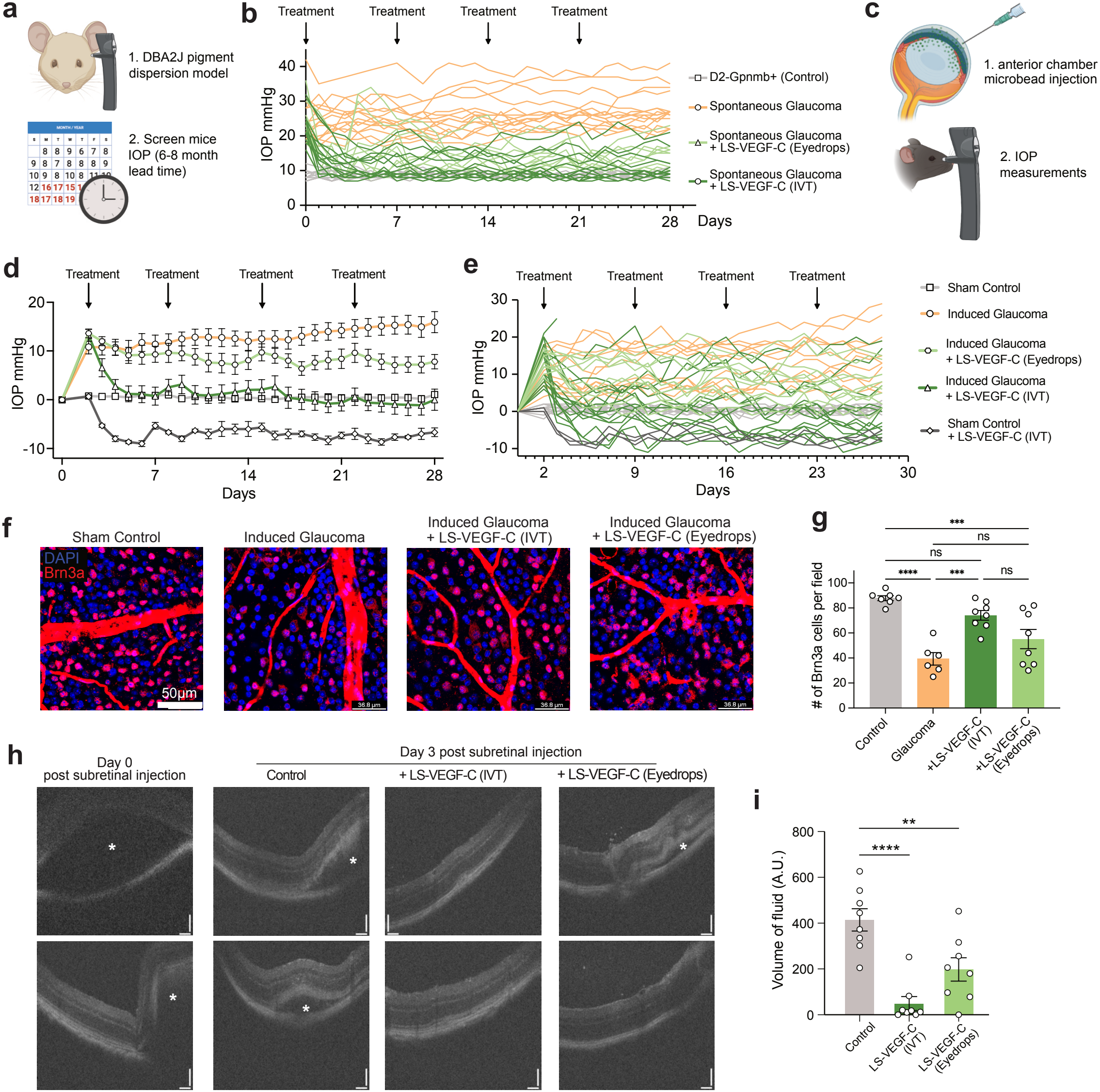
LS-VEGF-C lowers intraocular pressure and confers neuroprotection in 2 different glaucoma models and promotes subretinal fluid clearance. a, Scheme of DBA2J pigment dispersion mouse model of spontaneous glaucoma and IOP follow-up. **b,** Individual IOP measurements of D2-Gpnmb^+^ control (*n* = 17) and DBA2J spontaneous glaucoma mice (*n* = 15) or DBA2J mice treated with LS-VEGF-C by IVT injection (*n* = 13) or Eyedrops (*n* = 11). **c,** Scheme of microbead mouse model of glaucoma and IOP measurements. **d, e,** Summary (**d**) and individual (**e**) measurements over 28 days in sham control mice left untreated (*n* = 17) or treated with IVT injection of LS-VEGF-C (*n* = 3), and mice with microbead-induced glaucoma left untreated (*n* = 11) or treated with LS-VEGF-C by IVT injection (*n* = 16) or with topical eyedrops (*n* = 10). **f, g,** Fluorescence microscopy images of retinas (**f**) and quantification of Brn3a⁺ RGCs per field (**g**) from sham control group (*n* = 7), and microbead-induced glaucoma model (*n* = 6), or glaucoma treated with IVT injection of LS-VEGF-C (*n* = 7), or topically LS-VEGF-C eye drops (*n* = 8) (Brn3a, red; DAPI, blue). **h,** OCT images of subretinal fluid retention following subretinal PBS injection of WT mice with or without LS-VEGF-C treatment. White asterisks indicate subretinal fluid. **i,** Quantification of subretinal fluid in (**h**) on day 3 after subretinal injection (*n* = 8 per group). Data are shown as mean ± s.e.m.

## Methods

### Mice

Six-to-ten-week-old mixed sex C57BL/6J mice, DBA2J and DBA/2J-Gpnmb^+^/SjJ mice were purchased from Jackson Laboratory, and subsequently bred and housed at Yale University. All procedures used in this study (sex-matched, age-matched) complied with federal guidelines and the institutional policies of the Yale School of Medicine Animal Care and Use Committee.

### Cells

For Western blot and MTT assays, human umbilical vascular endothelial cells (HUVECs) and human dermal lymphatic endothelial cells (HDLECs) were obtained from PromoCell. They were cultured in MV media with supplements (PromoCell, C-22020): 5% fetal calf serum, 0.004 mL endothelial cell growth supplement/mL, 10 ng/mL recombinant human EGF, 90 μg /mL heparin, 1 μg/mL hydrocortisone.

For microfluidic assays, primary human dermal lymphatic endothelial cells (LECs), isolated from dermal tissues of neonatal donors, were kindly gifted from Dr. Young Kwon Hong (University of Southern California). These cells have been characterized using several lymphatic endothelial markers in Dr. Hong’s lab^48,49^ and verified to express LEC-specific marker Prox1 in colocalization with DAPI as shown previously^50^. Primary human dermal microvascular blood endothelial cells (BECs) were purchased from Lonza. Both LECs and BECs were cultured in EGM-2MV media (Lonza, Switzerland), used in their passages 6-12. All cell types were maintained in standard tissue culture incubators at 37°C, 95% humidity, and 5% CO2.

### Mendelian randomization analysis

For the primary screen, 241 genes were identified by intersecting the Tier 1 druggable gene list^13,43^ with genes represented in the deCODE proteomics dataset^11^. Glaucoma summary statistics were obtained from the multi-trait GWAS^12^. MR analyses followed the previously described procedure^43^. MR estimates were calculated using the Wald ratio when a single instrument was available and inverse-variance weighting when multiple instruments were available. The *FLT4* association was next assessed using FinnGen pQTL data^51^ (https://www.finngen.fi/en/access_results), eQTLGen data^52^ (https://eqtlgen.org/cis-eqtls.html), and GTEx v8 eQTL data^53^ (whole blood) paired with the same glaucoma outcome dataset. SMR and HEIDI analyses were performed using the SMR software with deCODE *FLT4* pQTL and glaucoma GWAS summary statistics as inputs^54^. The top associated cis-eQTL for each probe was selected as the instrumental variable for the SMR analysis^55^.

To further investigate the potential mechanisms underlying the protective association of *FLT4*, we repeated *FLT4*-targeted analyses using GWAS summary statistics for intraocular pressure (IOP)^17^ and retinal nerve fiber layer (RNFL) thickness^18^ in place of the multi-trait glaucoma GWAS. MR analyses were performed using FLT4 pQTL data from the deCODE and FinnGen proteomics datasets and eQTL data from the eQTLGen and GTEx v8 transcriptomics dataset, following the same procedures described above. SMR and HEIDI analyses were also repeated using deCODE FLT4 pQTL data for each outcome. These analyses were conducted as exploratory investigations of potential mechanisms linking FLT4 regulation to glaucoma risk.

### Yeast Display and Directed Evolution

14 residues were identified from structural analysis of 4BSK (human VEGFR-3/VEGF-C complex) and 2X1W (human VEGFR-2/VEGF-C complex). A library randomizing these residues (Extended Data Fig. 2b) was constructed using assembly PCR with the primers listed:

1 GCGGTTCTCTGGAAGTTCTGTTCCAGGGTCCGGGATCC

5 GGaCTGCAGTGCATGAACACCAGCACAGGTTACCTCAGCAAGACGTTGTTTGAA

7 AAACCAGTCACAATCAGTTTTGCCAATCACACTTCCTGCCGGTGCATG

8 cagatgaTCTGTAAACATCCAGTTTAGACATGCACCGGCAGGAAGTGT

9 GGATGTTTACAGAtcatctggatctagcGGATCTGCGGCCGCTTCT

10 TCGGAGATAAGCTTTTGTTCGCCACCAGAAGCGGCCGCAGATCC

The PCR products were further amplified with primers containing homology: Outer primers

Fwd Primer 1 5’GCGGTTCTCTGGAAGTTCTGTTCCAGGGTCCGGGATCC3’

Rev Primer 10 5’TCGGAGATAAGCTTTTGTTCGCCACCAGAAGCGGCCGCAGATCC3’

The resulting library theoretically contained 2.25 x 10^8^ transformants. Transformed yeast were recovered and expanded at 30 degrees in synthetic defined media with glucose (SDCAA): 2% glucose, 0.67% yeast nitrogen base, 0.5% bacto casamino acids, 0.54% sodium phosphate dibasic, 0.86% sodium phosphate monobasic. Display induction occurred at 20 degrees in SGCAA, which is the same as SDCAA but with 2% galactose instead of glucose.

The library went through 6 rounds of selection including: Round 1 (1uM mVEGFR3-b+SA-beads, MACS); Round 2 selection (1uM mVEGFR3-SA-PE + Myc-647, FACS); Round 3.2 selection (sequential selection, first 1uM R2 monomer counter selection, then 100nM R3 positive selection, both by FACS); Rd 4.2 selection (sequential selection, first 0.25uM R2 tetramer counter selection, then 10nM R3 positive selection, both by FACS); Round 5.2 selection (sequential selection, first 0.5uM R2 tetramer counter selection, then 2nM R3 positive selection, both by FACS); Round 6.2 selection (sequential selection, first 0.5uM R2 tetramer counter selection, then 1nM R3 positive selection, both by FACS)

### Mouse VEGFR purification and biotinylation

Mouse VEGFR2 (amino acids 20-326) and VEGFR3 (amino acids 25-329) were cloned into the pEZT_Dlux vector with an N-terminal H7 signal peptide and a C-terminal Avi-Tag and hexahistidine tag. Plasmids were transiently transfected into Expi293 cells using the Expifectamine 293 transfection kit (Thermo Fisher) according to the manufacturer’s instructions. After 3-5 days, expression supernatants were subjected to Ni-NTA chromatography purification and further purified by size-exclusion chromatography (SEC650 column, Bio-rad) into a final buffer of HEPES buffered saline (HBS; 10 mM HEPES, pH 7.5, 150 mM NaCl). For protein biotinylation, proteins were expressed with a C-terminal biotin acceptor tag (AviTag)-GLNDIFEAQKIEWHE. After Ni-NTA chromatography, protein biotinylation was carried out at room temperature for 2 h with soluble BirA ligase enzyme in 0.1 mM bicine (pH 8.3), 10 mM ATP, 10 mM magnesium acetate, and 0.5 mM biotin (Avidity, BIO500). Biotinylated proteins were then purified by SEC as described above. Biotinylation efficiency was assessed using an SDS-PAGE streptavidin-shift assay.

### Flow cytometry and cell sorting

For endothelial cell preparation and AKT phospho-flow staining, the cornea, retina, choroid and optic nerve were dissected and digested with 1 mg mL⁻¹ collagenase D (Roche) and 30 μg mL⁻¹ DNase I (Sigma-Aldrich) in RPMI at 37 °C for 45 min. Tissues were mechanically dissociated by pipetting, passed through a 70-μm filter and centrifuged at 500 × g for 5 min. Cells were resuspended in FACS buffer (PBS containing 2% FBS and 1 mM EDTA), blocked with TruStain FcX (BioLegend, 101320) for 10 min at 4 °C and stained for surface markers on ice for 30 min. Cells were then fixed and stained for phosphorylated AKT using the BD Phosflow kit according to the manufacturer’s instructions. Samples were acquired on an Attune NxT flow cytometer and analysed using FlowJo v10.8.1.

### Surface plasmon resonance (SPR)

Affinity measurements were performed on a BIAcore T200 instrument using a Biotin CAPture kit (Cytiva) at 25°C. Biotinylated mouse VEGFR2 and VEGFR3 were immobilized to the chip surface at RUmax densities ranging from 140-450 response units and serial dilutions of VEGFC and muteins were exposed to the surface for 120 seconds. Dissociation was then tracked for 60 seconds. Experiments were performed in HBS-P^+^ buffer (10 mM HEPES pH 7.4, 150 mM NaCl, 0.005% surfactant P20) (Cytiva) at a flow rate of 30 µl/min. Data analysis and determination of equilibrium and kinetic parameters were carried out with the Biacore T200 evaluation software assuming a 1:1 Langmuir binding model. Binding curves were exported and plotted using Prism software (GraphPad).

### Structural modelling and sequence alignment

Published structures of human VEGF-C bound to the D2–D3 regions of VEGFR-2 (PDB 2X1W)^26^ and VEGFR-3 (PDB 21EI)^28^ were superposed on the VEGF-C dimer in PyMOL (v3.1.5.1) (Cα RMSD = 1.036 Å).

Complexes of WT mVEGF-C and LS-mVEGF-C with mVEGFR-2 or mVEGFR-3 D2–D3 were predicted using AlphaFold 3^29^ via the AlphaFold Server, from residues 110–211 of mVEGF-C, 143–325 of mVEGFR-2, and 151–326 of mVEGFR-3, with five structural predictions generated per complex using a single random seed. Top-ranked models were selected based on the AlphaFold 3 ranking score (0.8 × ipTM + 0.2 × pTM, with additional adjustments for predicted disorder and steric clashes; 0.69 and 0.80 for the VEGFR-2 and VEGFR-3 complexes, respectively)^29^, and were superposed on LS-mVEGF-C as above (Cα RMSD = 0.31 Å). Interface polar and electrostatic contacts were assigned using PDBePISA^56^ with distance cutoffs of 3.5 Å for hydrogen bonds and 4.0 Å for salt bridges, and structural figures were prepared in UCSF ChimeraX (v1.9)^57^.

Human and mouse VEGF-C (UniProt P49767, P97953), VEGFR-3 (P35916, P35917) and VEGFR-2 (P35968, P35918) sequences were aligned using Clustal Omega^58^ and visualized using ESPript 3.2^59^. Secondary-structure elements, the VEGF-C L1–L3 loops and disulfide bonds were annotated from the experimentally determined hVEGF-C–hVEGFR-3 complex structure (PDB 21EI)^28^.

### Western blot

Cultured primary lymphatic endothelial cells (HDLEC, Promocell) were stimulated with 100ng/ml of WT-VEGF-C or LS-VEGF-C for 5 or 30 minutes. Then, cells were washed with PBS and lysed in RIPA buffer with protease and phosphatase inhibitors cocktails. All protein lysates were then centrifuged 15 min at 16000g at 4 °C and supernatants were isolated. Protein concentrations were quantified by BCA assay (Thermo Scientific, 23225) according to the manufacturer’s instructions. 30 ug of protein were diluted in Laemmli buffer (Bio-Rad, 1610747) boiled at 95 °C for 5 min and loaded in 4–15% acrylamide gels (Bio-Rad, 5678084). After electrophoresis, proteins were transferred onto a nitrocellulose membrane using a Transblot Turbo device (Bio-Rad). Membranes were incubated in TBS 0.1% Tween supplemented with 5% BSA for 1 h to block non-specific binding and incubated overnight at 4 °C with the following antibodies: VEGFR2-Y1175 (Cell Signaling, 2478S, dilution: 1/500), pERK1/2 (Cell Signaling, 4370S, dilution: 1/1000), ERK1/2 (Cell Signaling, 4695S, dilution: 1/500). Then, membranes were washed 4x 10 min in TBS 0.1% Tween and incubated with goat anti-rabbit IgG (H+L) secondary antibodies (Vector laboratories, PI-1000) diluted 1/5000 in TBS 0.1% Tween 5%BSA for 2 h at room temperature. After 4x 10 min PBS wash, western blot bands were acquired using ECL western blotting system (Thermo Scientific, 32106) on a Biorad ChemoDoc image analyzer. Densitometric analyses were performed on ImageJ.

### Microfluidic vessel models

LECs and BECs used in microfluidic assays were obtained and cultured as described above. Microfluidic devices were fabricated using a soft lithography method as we performed previously^50,60–62^. Briefly, the human lymphatic vessel (LV) or blood vessel (BV) chip was composed of a polydimethylsiloxane (PDMS) housing for two channels. The PDMS (Sylgard 184, Dow-Corning, Midland, MI) was formed by mixing with a curing agent from the Sylgard PDMS kit at a 10:1 ratio of base to curing agent and poured into silicon master molds for overnight curing at 80 °C. After removal from the molds, the PDMS was treated with plasma etching and attached to a cover glass. The devices were then treated with 0.01% poly-L-lysine (Sigma, St Louis, MO) for 1 hour and 1% glutaraldehyde for 30 minutes, then rinsed thoroughly overnight. The channels of the device were prepared by inserting steel acupuncture needles of 0.25 mm diameter, sterilized, and coated with bovine serum albumin (BSA). Rat tail collagen 1 hydrogel (Corning, at final collagen concentration: 2.5 mg ml^−1^) was pipetted into the devices to form a cohesive extracellular matrix and polymerized for 50 minutes at 37 °C. For our purposes, the collagen 1 ECM was chosen for support of endothelial cell growth as used in past studies from our lab^62^ and based on behavior in vivo^63^. Similar studies have found that a 2.5 mg mL^−1^ collagen 1 hydrogel is characterized by a G′ of 62.14 ± 4.87 Pa and supports vascular tube formation as well as lymphatic extracellular matrix^64–66^. Ensuing overnight media washing and needle removal, LECs or BECS were added to one of the two channels by resuspending the cells at 1.25 × 10^6^ cells per mL in media and introducing the cell solution to a single channel to allow cell adhesion to the 3D collagen matrix for 10 minutes before washing out excess cells with growth medium. The devices were incubated for 1–2 days on a rocking platform in the tissue culture incubator, replenishing culture media daily. For determining the shear stress imparted by a rocker, we assumed that the culture medium is a Newtonian fluid in which the viscous stresses arising from its flow, at every point, are linearly correlated to the local strain rate, as detailed in our previous study^62^. We determined that the shear stress created by the rocker, 3.5–4.5 dyne per cm^2^ falls within the physiological range of 4–12 dyne per cm^2^ seen in rat mesenteric pre-nodal lymphatics^67^.

### Lymphatic drainage

For measuring lymphatic drainage (fluid uptake) in the microfluidic chip devices, fluorescently labeled dextran (70 kDa, FITC, Life Technologies, Carlsbad, CA) was mixed into the EGM-2MV media solution at a dilution of 1:1000 and added to the reservoirs on the opposite side of the lymphatic vascular channel to establish an interstitial fluid pressure gradient across the collagen 1 hydrogel toward the lymphatic vessel. After allowing the fluid flow to reach equilibrium after 16 hours, the media was collected from reservoirs on both the vascular and avascular sides, and the samples were weighed to find the fluid volume collected given the known density of the nanoparticle solution. The concentration of nanoparticles in the collected samples was then found by fluorescence spectroscopy using a SpectraMax M2 Microplate Reader (Molecular Devices, San Jose, CA) and SoftMax^®^ Pro 7 software with a standard curve of known concentrations in media. The degree of nanoparticle drainage was then determined as the percentage of total nanoparticles loaded that were drained to the lymphatic vascular channel.

### Blood vessel permeability

Blood vessel permeability (fluid leakage) in microfluidic devices was measured as described previously ^60,61,68^. Briefly, the same FITC–dextran was mixed in the media solution (dextran concentration in the solution: 25 µg/mL) and 50 μL of the dextran solution was added to one reservoir that is connected to the other reservoir through the blood vascular channel. This initial hydrostatic pressure allows fluid to fill the vessel lumen. We imaged the vessel area (in a 10x field) that is sufficiently far from the dextran injection to minimize data fluctuation due to the initial loading pressure. We imaged dextran diffusion to collagen matrix for 5 minutes after injection every 5 seconds with an SP8 confocal microscope (Leica, Germany). We adopted the automized MATLAB code developed previously, which in summary determines a linear fit for the integrated density of fluorescence signal in the interstitium (gel) over time and taking the slope of that fit as the diffusive permeability in cm/s, to quantify permeability from time-lapse images^60,61,68^.

### Lymphangiogenesis and angiogenesis assays

For lymphangiogenic and blood vessel angiogenic studies, engineered lymphatic and blood vessels were cultured in one channel of the aforementioned microfluidic devices, with the distance between adjacent channels decreased from 5 mm to 1 mm. LS-VEGFC or WT-VEGFC (both 40 ng/mL) was added to the adjacent channel in media to create a cytokine gradient inducing endothelial sprouting. The chips fabricated specifically for LV lymphangiogenesis studies were identical to the ones produced as described previously, apart from the ECM being replaced with a fibrin-collagen composite hydrogel, which has been shown to be more amenable to lymphangiogenesis within in vitro microfluidic culture ^69^. The fibrin gel was created similar to methods used by Chen et al.^69^. Briefly, 30 mg of bovine fibrinogen (Sigma-Aldrich) was dissolved in 5 mL of sterile PBS at 37°C on a rocking platform. The 6 mg/mL fibrinogen solution was mixed with a 1 mg/mL collagen 1 hydrogel solution formulated using the methods described previously at a 3:1 ratio to create the fibrinogen-collagen composite hydrogel, which was aliquoted and combined with thrombin solution (Sigma-Aldrich) at a ratio of 4 U thrombin to 10 mg of fibrinogen to form a polymerized fibrin gel. The devices were then incubated for 12 days to allow for endothelial sprouting before fixation and imaging.

### Immunofluorescence staining and imaging in microfluidics

For immunofluorescent staining and imaging, microfluidic devices were fixed with 4% paraformaldehyde (Electron Microscopy Sciences, Hatfield, PA). Fixed devices were permeated with PBST (0.3% Triton-X in PBS), then blocked with 3% BSA in PBS overnight at 4°C. Primary antibodies detecting VE-cadherin (Santa Cruz Biotechnology, Dallas, TX, 1:100) were incubated in a blocking buffer overnight at 4°C and then washed with PBS. Secondary antibodies (all from Invitrogen, 1:500), phalloidin (Life Technologies, 1:200), and DAPI (Sigma, 1:500) were subsequently incubated in a blocking buffer overnight at 4°C in the dark and washed with PBS once more. Confocal images were acquired with an SP8 confocal microscope (Leica) with a 40× objective. Obtained fluorescent images were z-stacked and adjusted for brightness and contrast using ImageJ^70,71^. Lymphangiogenesis and angiogenesis were quantified by counting the number of distinct sprouts branching from the vessel and measuring along the length of these sprouts from start to end.

### MTT Assay

Using a 96 well plate, 10,000 cells per well were seeded. Cells were first starved for 12 hours in RPMI medium without supplements, before undergoing a wash with PBS and then being treated to experimental conditions. Negative controls were treated to RPMI medium with 1% FBS supplement. Experimental conditions consisted of the addition of 100 ng/mL of VEGF-A, WT-VEGF-C, or LS-VEGF-C to the negative control media (RPMI medium with 1% FBS supplement). A standard curve was made with cell titration. 10 μL of a 12 mM MTT stock solution was then added to each sample. After homogenizing each well by pipetting up and down, absorbance was made at 570 nm and cell count was determined by matching to the standard curve.

### Topical administration and ocular injections

For topical administration, 5 μL of WT-VEGF-C or LS-VEGF-C solution (1 μg μL⁻¹) was applied to the ocular surface. For ocular injections, mice were anaesthetized by intraperitoneal (i.p.) injection of ketamine (50 mg kg⁻¹) and xylazine (5 mg kg⁻¹). WT-VEGF-C or LS-VEGF-C (1 μg μL⁻¹; 1 μL per eye) was delivered into the vitreous, or into the anterior chamber through the limbus, using a Hamilton syringe. Artificial tear ointment was applied after injection.

For combination therapy, mice received an IVT injection of LS-VEGF-C. Two days later, mice were anaesthetized with the same ketamine and xylazine regimen and received topical administration of an FDA-approved glaucoma drug.

### Fundoscopy, fluorescein angiography and OCT

AAV vectors encoding VEGF-A, WT-VEGF-C or LS-VEGF-C were administered intravitreally at 3 × 10¹² viral particles in 1 μL per mouse. Thirty days after intravitreal AAV administration, mice were anaesthetized by i.p. injection of ketamine/xylazine as described above. Sodium fluorescein (100 μL, 1 mg mL⁻¹; Santa Cruz, sc-206026) was administered via tail vein injection, and pupils were dilated with 1% tropicamide (Akorn). After 5 minutes incubation, the mice were placed upon a mount for fundus, fluorescein angiography, OCT imaging on Phoenix MICRON® IV imaging microscope.

For Evans blue readouts, Evans blue was injected intraperitoneally. After 2 hours mice were euthanized and perfused with PBS. The retinas were then isolated and homogenized, before running on a plate reader (Abs at 620 nm).

For the fluid clearance assay, 3 μL of PBS was injected into the subretinal space. Mice in the treatment groups then received LS-VEGF-C topically or intravitreally. OCT images were acquired on days 0 and 3, and subretinal fluid was quantified from the day 3 images.

### Measurements of intraocular pressure

Intraocular pressure (IOP) was measured following the consensus recommendations^72^. Mice were exposed to brief exposure of isoflurane for sedation, after which intraocular pressure was measured by an iCare tonometer. Mice were positioned consistently, such that the probe was perpendicular to the surface of the eye when the measurements were taken. Each IOP value was the average of six measurements obtained in one sedation session.

### Large animal experiments

All large animal work was performed under contract at Comparative Biosciences, Inc. (786 Lucerne Drive, Sunnyvale, CA 94085) under protocols approved by that institution’s IACUC: proposal CB-I-9290 for the rabbit study (study number CB22-6047-O-EF) and proposal CB-I-9291 for the minipig study (study number CB22-6048-P-EF). Neither study was conducted under FDA Good Laboratory Practice regulations (21 CFR Part 58), and no protocol deviations were recorded in either. Nine male New Zealand White rabbits (*Oryctolagus cuniculus*), 8–10 weeks old and 1.5–2 kg, were obtained from Western Rabbitry. Nine male Göttingen minipigs (*Sus scrofa domestica*), 8–9 months old and 12–20 kg, were obtained from Marshall Bioresources. Animals of both species were acclimated for seven days and examined daily by the attending veterinarian during that period; all were released as clinically normal before randomization.

### Test article and dosing

LS-VEGF-C was produced in our laboratory and characterized before shipment. Receptor binding was confirmed by surface plasmon resonance, bioactivity by ERK phosphorylation and lymphatic endothelial cell proliferation assays, and purity and concentration by HPLC (single peak; stock 16 mg/mL, diluted to 15 mg/mL before shipment). Aliquots were shipped frozen and stored at −20 °C at the test facility. Dosing solutions were prepared at 20 mg/mL in PBS and supplied as premeasured aliquots; vehicle was PBS alone (Corning). Both species were divided into four groups and dosed bilaterally on Day 0 only, with a dose volume of 20 µL per eye. For intravitreal administration, animals were anesthetized with isoflurane in oxygen and received proparacaine.

### Intraocular pressure measurements

IOP was measured with an iCare TonoLab rebound tonometer and reported in mmHg. Both eyes were measured in triplicate twice daily, in the morning and again roughly six hours later, five days per week through Day 11.

### Clinical observations, body weight and food intake

Animals were observed once daily for morbidity, mortality and overt signs of toxicity throughout acclimation and the in-life phase. Body weights were recorded before dosing on Day 0, weekly thereafter, and at necropsy. Food consumption was recorded daily per animal.

### Mouse models of glaucoma and retinal excitotoxicity

Microbead model was adapted from Sappington et al.^37^, the mice were anesthetized through i.p. injection of ketamine/xylazine as described above and then received intracameral administration of polysterene beads (sterile 15-μm polystyrene microbeads, conjugated to Alexa Fluor 488 chromophore, in a 1 × 10^6^ microbeads/mL solution (Molecular Probes, Eugene, OR). Artificial tear ointment was then placed topically to avoid drying out the cornea.

NMDA excitation study was adapted from Schlüter et al.^73^, 10 nmol of NMDA was delivered intravitreally and RGCs were evaluated at day 1 post injection by confocal microscopy of retinal wholemounts, as described below.

### Tissue processing and microscopy

For retinal wholemounts, mice were first enucleated, and the eyes were then fixed in 1% formaldehyde. Upon careful removal of the optic nerve, cornea, and the sclera, the isolated retina was then dissected into quarters with cuts halfway to the optic nerve after staining with Brn3a and DAPI, confocal imaging was done on a Leica SP8 microscope.

For cross-section of the optic nerve, the optic nerve was fixed in 2.5% glutaraldehyde in 0.1M PB overnight. After washing 3x with 0.1M PB, the nerves were osmicated (1% osmiumtetroxide) for 2 hours. Next, the nerves were washed 3x in 0.1M PB, followed by a ddh20 wash and a 50% ethanol wash. The nerves were kept in 1% uranyl acetate in 70% ethanol for 2 hours. The nerves were washed 3x each in 95% ethanol and absolute ethanol. The nerves were then washed 2x in propylene oxide and left in a solution of 50% propylene oxide, 50% durcupan for 4 hours. The nerves were then embedded with the part of the nerve proximal to the eye situated as the area of interest in embedding molds filled with pure durcupan overnight, and placed in a 60 °C oven for 2 days for curing. The embedded nerves were then trimmed, and sections were cut on a microtome and collected on Formvar-coated single slot copper grids. The sections were imaged using a Philips Tecnai T-12 Biotwin electron microscope at varying magnifications.

## Statistical analysis

Statistical analyses were performed using GraphPad Prism software and experimental data are presented as mean ± s.e.m unless otherwise indicated. Comparisons between groups were made by one-way or two-way ANOVA with Dunnett’s or Tukey’s HSD multiple-comparisons test, or by two-sided exact rank-permutation tests with Holm correction, as indicated in each legend. *P < 0.05, **P < 0.01, ***P < 0.001, ****P < 0.0001; ns, not significant.

## Graphical illustrations

Graphical illustrations were made using BioRender (https://biorender.com/)

